# CAAMS: A scalable and adaptable continuous and automated arthropod monitoring system

**DOI:** 10.64898/2026.11.25.769113

**Authors:** Robert Neefjes, Jim Zonneveld, Jonna Kulmuni, Patrick Krapf

## Abstract

Monitoring arthropod activity and survival is often limited by labour-intensive, error-prone manual observations and reduced opportunities to assess activity at night. Several automated monitoring systems have been developed recently. Yet, they suffer from limitations, such as being specific to certain organisms and their respective activity speeds, and requiring visible light for optimal results, which can alter nighttime activity and behaviour. Here, we describe an open-source and low-cost automated camera system that monitors 384 Formica wood ants over multiple days using both visible and near-infrared light. The system uses a Raspberry Pi single-board computer with two NoIr cameras to generate images at user-defined time intervals. A modifiable script automatically compares the generated images to detect movement using a per-individual pixel-change value per time interval. We validated the system by testing Formica wood ants over 24 hours and comparing survival data from manual and automated observations. Automated observations correlated positively with manual observations and closely matched manual curves in survival curves. We then tested the automated setup by simultaneously assessing 384 wood ants over multiple days. The system successfully captured biologically relevant activity and survival patterns. The presented setup provides a validated, inexpensive and scalable tool to automatically quantify activity and survival in arthropods, especially for species with relatively continuous movement and under controlled, top-down imaging conditions. It advances similar systems through its adaptability, scalability, and ability to be used over multiple days and nights.

**Summary statement:** We present a low-cost, open-source, and scalable automated monitoring system using a Raspberry Pi, cameras, and near-infrared light to simultaneously track activity and survival of hundreds of organisms.

## Introduction

Animals exhibit a diverse repertoire of behaviours, including foraging, mating, and agonistic interactions (Kappeler, 2021). Intrinsic and extrinsic factors influence these behaviours. Intrinsic factors include circadian rhythm, hunger, or the start of the mating period (Goud & Swain, 2026; Nanfack-Minkeu & Sirot, 2022; Wicher, 2007). Extrinsic factors include the presence of predators or environmental changes (Dröge et al., 2017; Lima & O’Keefe, 2013; Milewski et al., 2022; Musolin & Saulich, 2012), such as exposure to pathogens, heat, or drought (Khaliq et al., 2014; Gely et al., 2019), affecting animals’ fitness or survival. A common method for investigating the effects of such factors is to determine an organism’s survival under specific conditions (e.g., Bujan et al. 2016; Yamada et al., 2026). This is often done by monitoring an organism’s activity over a set period, with activity assessed visually at fixed intervals (Whyte et al., 2023).

Monitoring organisms over extended periods presents several practical and methodological problems. First, only a limited number of organisms can be simultaneously monitored by a single observer. Second, it is often logistically difficult to monitor organisms continuously during 24-hour period, especially at night. If such observations only last one or a few days, monitoring can be conducted manually. For example, Whyte et al. (2023) manually monitored ants of the species Linepithema humile continuously for 56 hours, observing them every 2 hours for the first 12 hours, then every 4 hours. However, continuous monitoring over multiple weeks or even months is almost impossible. Third, extended night monitoring over multiple days can lead to observational problems such as observer bias and errors (Mahtani et al., 2018; Tuyttens et al., 2014). Such biases or errors may even increase in frequency with tiredness. Fourth, night observations can cause artefacts when visible light is used to observe organisms. Red or infrared light can avoid drastically disturbing or affecting organisms; for example, arthropod vision generally does not extend into the near-infrared spectrum, allowing observation while the organisms experience darkness (Berthier & Schöllhorn, 2026). Lastly, if activity is not measured during the night, data is lacking, which can lead to biases in the analyses. These drawbacks highlight the need for automated monitoring systems that objectively record activity over extended periods.

Over the last decade, several automated systems have been developed to track activity and survival in organisms. For example, Stroustrup et al. (2013) developed the “Lifespan Machine,” which uses flatbed scanners to image nematodes over time and derive survival curves from their movement patterns. Puchalt et al. (2021) introduced a camera-based system that tracks nematode movement and differentiates individuals within the same enclosure. Ohlsson et al. (2023) designed a time-lapse system to monitor plant germination and growth. Salerno et al. (2026) designed a monitoring system to observe solitary bees. These examples reflect a growing trend toward more objective, measurable, and scalable monitoring of organisms’ activity and status through image-taking software. However, current systems have significant limitations. For example, flatbed scanners (Stroustrup et al., 2013) work well for small, slow-moving organisms but are less effective for larger, faster organisms, as movement during scanning can cause blurred images or double exposures (Göröcs & Ozcan, 2014). Furthermore, many camera-based systems rely on visible light (Puchalt et al., 2021; Ohlsson et al., 2023), which may alter organisms’ activity (Owens & Lewis, 2018).

Here, we present an open-source, automated monitoring system that uses near-infrared lights for night measurements, for the first time to our knowledge, allowing continuous, objective records of red wood ant (Formica rufa group sensu stricto) activity over multiple days and nights. Specifically, we used a two-camera Raspberry Pi © system—a relatively low-budget, scalable setup—to simultaneously quantify the activity and survival of almost 400 ants. Our system can be adapted to different species and for different environmental conditions, reducing manual workload and observer bias. More generally, our system can improve the reproducibility and efficiency of survival and activity studies in arthropods.

## Materials and method

### Aim and technical description of the setup

The aim of the setup was to create an automated monitoring system that allows us to simultaneously quantify the activity and survival of 384 wood ants over multiple days. To achieve this, we used two cameras, each attached to a Raspberry Pi 5, mounted on a custom-made wooden structure. The cameras filmed ants stored in individual 1.5 ml Eppendorf tubes on custom-made racks from a top-down position. Below, we describe the physical characteristics and the camera system.

### The physical characteristics of the setup

To film ants from a top-down position, we created a custom wooden structure (90 cm length × 65 cm width × 60 cm height; Fig. 1 A-B), based on the measurements of standardised boxes (Eurobox 60 × 40 × 7.5 cm). Using cable ties, we attached the Raspberry Pi 5 and both cameras at the top of the wooden structure facing down onto the standardised boxes. Ants were transferred individually to 1.5 ml Eppendorf tubes, and these tubes were placed horizontally on custom-made racks made from white poly-methyl-methacrylate (PMMA) sheets that were laser cut (see ‘Data and resource availability’ section for the STL files to of the racks). The racks were placed inside the standardised boxes. To generate a high contrast between the ant and the background, we placed sheets of white A4 standard printing paper underneath the racks on the floor of the standardised boxes. These racks, with the ants in tubes, were placed so they were in view of one of the cameras. See Figure 1 B for a photograph of the final setup. We used two light sources for day and night observations. During the day, two F58W/2084-t8 tube lights (Sylvania, Budapest, Hungary) provided visible light. Light from directly above the setup was blocked (Fig. 1 C-D) to minimise reflection into the camera sensor. At night, the setup used two 12W near-infrared LED light arrays (Tangxi, Hengshan, PRC), emitting at 880 nm. The light arrays were aimed at the test organisms at two angles (30 degrees and -30 degrees; Figure 1B) to minimise unwanted shadow contrast. The near-infrared LED arrays were powered by a 12 V, 1 A power supply each (Security-01, Dongguang, PRC).

**Figure 1.**
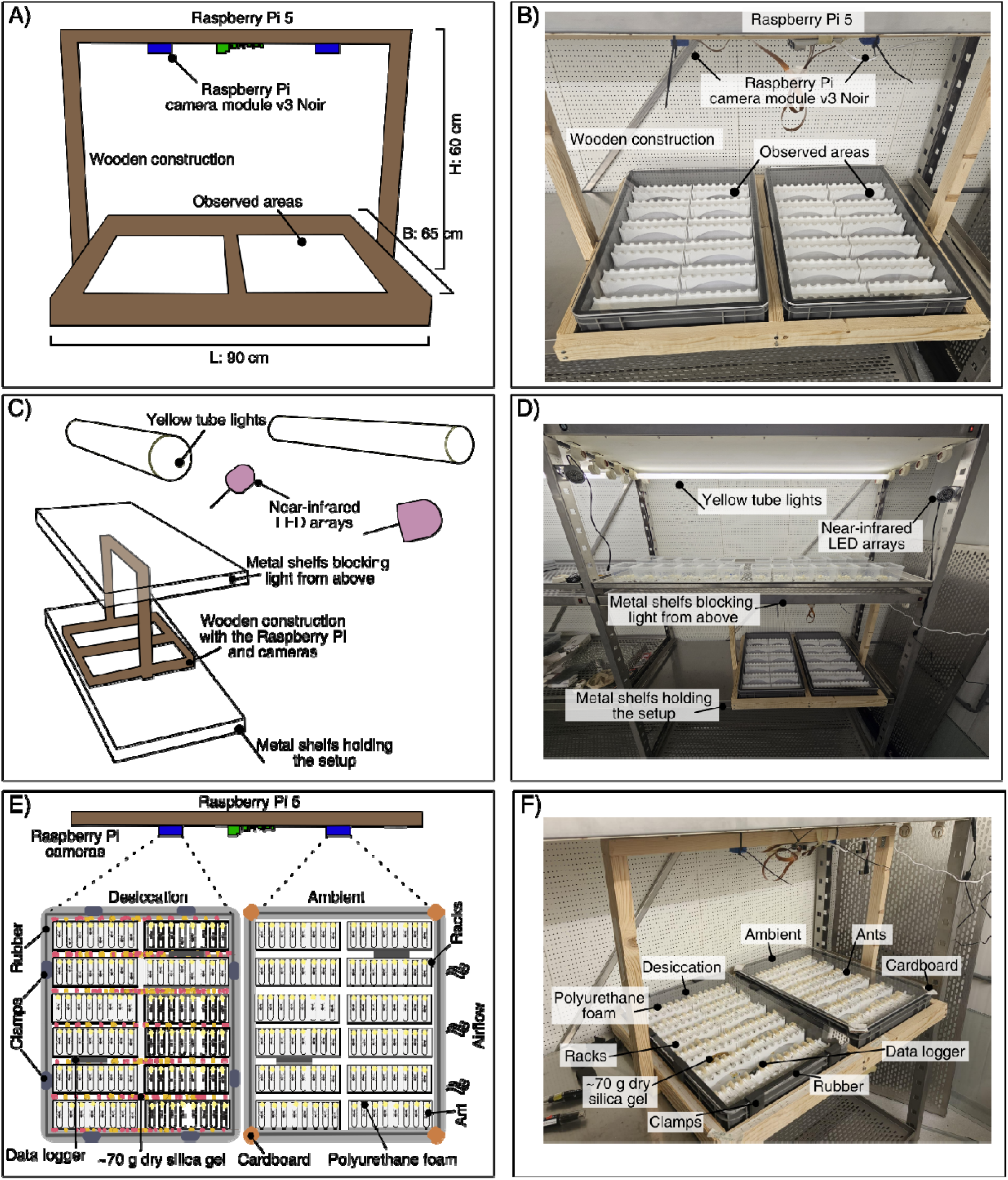
Schematic overviews of the setup and program. A) Schematic overview and B) a picture of the wooden construction including measurements in cm, the placement of Raspberry Pi (green colour) and the two cameras (blue colour), and the observed areas inside the standardised boxes. C) Schematic overview and D) a picture of the base setup showing the position of the yellow tube lights and the near-infrared lights (purple colour) in relation to the wooden construction. E) Schematic overview and F) a picture of the experimental setup to assess reliability and scalability. It shows the tested desiccation and ambient treatments. For both, we transferred ants individually to 1.5 ml Eppendorf tubes sealed with polyurethane foam, which allowed air flow. Tubes with ants were placed on white racks on standardised printer paper inside the standardised boxes. Inside the desiccation treatment, we added ca 70 g dry silica gel to reduce the relative humidity. We sealed the box with a transparent lid placed onto a rubber on the boxes and fixed with clamps to reduce the relative humidity to approx. 15 %. Relative humidity inside the boxes was measured with the data loggers. In the ambient treatment, the lid was placed onto the rubber, but continuous airflow was allowed by slightly lifting the lid with cardboard placed on all four edges of the boxes.

The camera system consisted of a 2GB Raspberry Pi 5, a small single-board computer running Raspberry Pi OS (Raspberry Pi, Cambridge, UK). The Raspberry Pi 5 can connect two camera modules and extend to eight or more when using a multi-camera HAT. The cameras used were Raspberry Pi Camera Module 3 NoIR cameras, which have an 11.9-megapixel sensor without an infrared filter (Raspberry Pi, 2026). Because they lack an infrared filter, the cameras can detect near-infrared light and monitor organisms at night. In the near-infrared range, these cameras have the highest sensitivity at around 880 nm (Howell et al., 2024). Each camera had a horizontal field of view of 102° and a vertical field of view of 67° (Raspberry Pi, 2026). The Raspberry Pi and cameras were mounted facing downwards on a wooden setup (Fig. 1A) and set 60 cm from the model organisms. We placed this setup in a climate-controlled room, with a 12h:12H Day:Night rhythm with a start of the day at 08:00 and the start of the night at 20:00. The temperature and relative humidity were 20 °C and 50% RH during the day and 17 °C and 75% RH during the night. Light settings were controlled using manual climate chamber settings to maintain the day/night rhythm. To store the collected data, the Raspberry Pi was equipped with a SanDisk Ultra © 64 GB SD card (SanDisk, Milpitas, USA) and Google Drive cloud storage.

### Preset and adjustable camera settings

To run the continuous monitoring system, we wrote a custom program in Python v3, which works on the bash command line. Below, we describe the preset and adjustable camera settings to observe 384 ants. With the preset settings, we coded the camera to take pictures rather than continuously film to reduce data storage. We coded the camera focus to 60 cm and set the ISO to 100 to ensure optimal focus and minimal image noise. Because the program views the image pixel by pixel, sensor noise could introduce artefacts. To counter this, we applied a 3-pixel-diameter Gaussian blur in the program, which smooths pixel values across a 3×3 region of the image. Subsequently, the photograph is converted to grayscale, with each pixel having a light intensity value between 0 and 255. A value of 0 denotes no light, and 255 denotes maximum light. The program checks for pixels in the picture where light intensity changes by a preset amount. Based on pilot studies, we selected a preset change of 10. Put differently, the program checks whether pixels with high light intensity have changed within the ROIs between two pictures. If the pixels have changed, the ant has moved, and vice-versa, no change in pixels means that an ant was not active.

Before running the program and starting the experiment, configure the adjustable settings using the following steps. 1) Set the name for the setup and each camera. 2) Set the day and night cycle, which specifies to the program when regular white light and near-infrared light are turned on during the day and at night, respectively. After setting these, a window appears showing the camera view, allowing you to 3) set the camera frame into ‘Regions of Interest’ (ROIs). ROIs can take any shape (e.g., rectangles, hexagons, etc.). This allows monitoring multiple individuals within their own ROI frames. Here, we use rectangles as ROIs. 4) Set the time interval between observations. It can be set to any preferred time interval (e.g., 1 second, 5 seconds, 10 minutes, 30 minutes, etc.). 5) The frequency of how often a picture will be saved. Note: the latter is a backup to save pictures. As soon as the first picture is taken, the program automatically sets the white balance and exposure time and saves these settings for all subsequent observations. When the light changes from day to night, the white balance and exposure automatically reconfigure to work optimally under the new conditions.

Once these settings are set, the system runs and takes pictures at the set interval until the user stops the program. Specifically, the program counts the number of pixels that have changed between the current picture (i.e., observation) and the last picture and saves the change as quantitative data in a CSV file. The program writes the data to the SD card and uploads it to cloud storage as an extra safety precaution. For a schematic overview of the full loop (Fig. 1C). In the next passages below, we describe two experiments, one ‘Experiment to validate the automated observations’ and one ‘Experiment to assess scalability and adaptability under two humidity treatments’.

### Experiment to validate the automated observations and test reliability

#### Sampling of ants

To test the automated system, we used ants of the Formica rufa group (specifically Formica polyctena, Formica rufa, and Formica pratensis; hereafter, Formica ants), collected from multiple mounds from two populations in the Netherlands. We collected ants from the nest surface by hand, stored them in a zip-lock bag with some nest material, and transported them to a laboratory at the University of Amsterdam. There, we transferred the ants into small plastic boxes (L: 11.5, W: 10, H: 8 cm) and provided them with sugar water until the experiment. The boxes were stored in climate cabinets (MLR-352H-PE, PHCbi, Tokyo, Japan) at 20 °C and 50% relative humidity during the day and 17 °C and 80% during the night. The climate cabinet followed a 12:12-hour Day:Night rhythm with the start of the day at 08:00 and the start of the night at 20:00.

#### Description of the automated and manual observations

This experiment tested whether the camera-based method provided a realistic, biologically meaningful quantification of arthropod activity. For validation, we tested 12 randomly chosen ants, each placed in a small 5-ml glass tube. We sealed these tubes with polyurethane packaging foam plugs. This allowed ample airflow while preventing the ants from escaping. These tubes were placed horizontally in custom tube racks. These racks, with the ants in tubes, were placed in view of one of the cameras. The ants were kept in the tubes for 24 hours, from 14:00 until 14:00 the next day. During this time, the program took a picture every 10 seconds and automatically quantified the activity over the 24 hours (detailed below in the section “Data analysis pipeline”). For each ant, we also conducted manual observations for 5 seconds every 30 minutes. These manual observations started at 14:07 and continued until 17:07, and the next day from 9:07 to 14:07. In total, we conducted 18 manual observations for each ant. The activity of the ants was noted on a scale of 0 to 2, with 0 = no movement (i.e., no discernible movement), 1 = partial movement (i.e., the individual only moves the limbs), and 2 = full movement (i.e., the individual moves a majority or the whole body). During these observations, we did not disturb the ants to check for a reaction, as this would affect the automated observations.

#### Data analysis pipeline

The automatic system processed the collected images using the following pipeline. 1) Selecting image pairs at different time intervals and calculating pixel change per individual, 2) filtering the data, and 3) normalisation of the readings across individuals. 1) To obtain measurements at different temporal resolutions, pictures were first selected based on four pre-defined time intervals (10 seconds, 1 minute, 10 minutes, and 30 minutes). We used these pictures to quantify similarities and differences between manual and automated observations. Each focal picture was compared with the subsequent picture at the specified time interval, and the pixel change per ant was recorded over time. 2) To exclude measurements that were likely caused by external disturbances rather than movement of the ants, a filtering procedure was applied to the calculated pixel-change measurements. Specifically, measurements in which a single ant showed a pixel change exceeding 10,000 pixels were considered as artefacts likely caused by external disturbances to the system, such as vibrations resulting from an engine or fan. As such, we removed the complete measurement time point for all individuals if values exceeded 10,000 pixels for a single ant. For the validation experiment, automated measurements that could have been affected by the manual observations were additionally excluded. This accounted for potential effects of shadows, vibrations, or other disturbances caused by the observer present during the observations. Specifically, all automated measurements recorded four minutes before the end of a manual observation until one minute after the observation were removed from the dataset. 3) Because larger individuals have a higher chance of detecting movement by a change in the pixels compared to smaller individuals, it was necessary to normalize the data across individuals. For this, the pixel change was expressed as a ratio, called “activity score”. Here, the largest pixel change per individual was set to 1, and a pixel change of 0 was set to 0. All subsequent analyses were conducted based on this activity score. An activity score of around 1 indicated a movement of at least one body length of the Formica ants. An activity score of 0.05 corresponded to minor movements (e.g. movement of antennae or legs), which manual observers are very unlikely to detect.

#### Spearman rank correlations and ordinal logistic regressions between manual and automated observations

To assess whether the automated measurements provide a realistic and biologically meaningful quantification of activity, we compared data retrieved from the program (automated observations) with manual observations of Formica ants using three analyses: Spearman rank correlation, ordinal logistic regression, and Kaplan-Meier survival analyses with log-rank tests (detailed below). Each manual observation was paired with the corresponding automated measurement for the same ant and time interval. The association between the automated activity score (continuous data; range from 0 to 1) and manual activity score (ordinal data; range from 0 to 2) was assessed using Spearman’s rank correlation coefficient (ρ; function cor) in RStudio v.2026.01.2 using R v.4.4.0 (packages used for data transformation: tidyverse v. 2.0.0 (Wickham et al. 2019), purrr v. 1.0.2 (Wickham and Henry, 2026), broom v. 1.0.6 (Robinson et al. 2026), MASS v. 7.3-60.2 (Venables and Ripley, 2002), readxl v. 1.5.0.1 (Wickham and Bryan 2026)). The analysis was performed across all individuals tested. A two-tailed test was used, with statistical significance set at p < 0.05. We also used ordinal logistic regression to assess how well the automated observation predicts a manual observation. For this, we used the function polr in the MASS package (Venables and Ripley, 2002). The response was the manual activity measurement, and the predictor was the automated activity score calculated separately for each time interval. This generated an odds ratio (OR) per 0.05 increase in the automated activity score, representing the odds of a higher manual score per 0.05 increase in the automated activity score.

#### Survival analyses and log-rank tests between manual and automatic observations

To create survival analyses from the automated and manual activity observations, we defined the ‘time of death’ for both automated and manual observations. For the automated observations, the time of death was the observation after the last time an individual showed an activity score of higher than 0.02 for three consecutive measurements (i.e., 30 minutes). Conversely, an individual was considered dead when no continuous movement was registered. In the manual observations, time of death was defined as the last time a score greater than 0 was observed.

Using this definition, Kaplan-Meier survival curves (packages survival v.3.8-6, survminer v.0.5.2, and ggsurvfit v.1.2.0) were calculated for the automated and manual observations for each time interval. These survival curves were compared using a pairwise Log-Rank test (function pairwise_survdiff). To account for multiple comparisons, the p-values were adjusted using the Bonferroni method. No significant difference between survival curves indicates comparable results. This type of analysis gave insight into whether the method can be applied to different species groups and experimental conditions.

### Experiment to assess scalability and adaptability under two humidity conditions

#### Sampling of ants

As detailed in the previous section, ants were sampled in the Netherlands and transported to a lab at the University of Amsterdam. After keeping some ants separated for the validation experiment presented above, the ants were divided into two plastic boxes and provided with sugar water until the experiment. The boxes were stored in two climate cabinets (MLR-352H-PE, PHCbi, Tokyo, Japan), corresponding to two treatments: ‘ambient’ (N = 192) and ‘warm’ (N = 192). In the ambient treatment, temperature and relative humidity were kept at 20 °C and 50% during the day and 17°C and 80% at night. In the desiccation treatment, temperature and relative humidity were kept at 23 °C and 50% during the day and 20 °C and 80% during the night. Both climate cabinets followed a 12h:12H Day:Night rhythm, based on natural circadian rhythm from the day of collection, with the start of the day at 08:00 and the start of the night at 20:00.

#### Scalability and adaptability of the automated system

To test the system’s reliability and scalability, we simultaneously tested 384 Formica ants over approximately three days. As in the previous experiment, individual ants were placed in 5ml glass tubes, sealed with polyurethane packaging foam plugs, and placed horizontally on custom white PMMA tube racks with standard white printer paper as the background. Each tube rack can hold 8 tubes. These racks were placed in a standardised grey 40×60×10cm plastic box. Each box contained 12 tube racks, for a total of 96 ants per box. In total, 4 boxes were used, for a total of 384 ants. Using two identical camera setups, each camera faced and observed one box.

After randomly placing the ants and recording their IDs and placements, we added 70 g of dry silica gel to two of the four boxes to reduce relative humidity (desiccation treatment). We then sealed the boxes that contained dry silica gel using a transparent PMMA sheet that we placed on top of the boxes onto a rubber. Lastly, we added eight custom-made clamps (Fig. 1 E-F). This procedure minimised airflow and allowed the relative humidity to drop to approximately 15%. For the boxes without dry silica gel, we did not use clamps but added cardboard to the four edges of the box to allow continuous airflow (ambient treatment, Fig. 1 E-F). Unlike the validation experiment, ants were maintained under these environmental conditions for multiple days. Activity was therefore assessed at 10-min intervals. As the analysis focused on the binary outcome of active versus inactive rather than on detailed short-term activity patterns, a higher temporal resolution was not required. The 10-min interval provided sufficient temporal resolution for this classification while keeping the resulting dataset manageable.

#### Survival analysis between desiccation vs ambient treatment

We performed a Kaplan-Meier survival analysis to assess whether survival patterns differed between desiccation and ambient conditions. We used the same definition of ‘time of death’ as described for the automated system in the validation experiment above. As before, we calculated Kaplan-Meier survival curves for the desiccation and ambient treatments and compared them using a log-rank test. Additionally, we performed Fisher’s exact test (fisher.test; base R stats package) over the full experimental time span to determine at which specific minute(s) the treatments differed significantly.

## Results

### Automated and manual observations correlated positively

Here, we validated whether the automated observations and the manual and automated measurements correlated positively for each of the four time intervals (10 seconds, 1 minute, 10 minutes, and 30 minutes; Tab. 1). The correlation values between automatic and manual measurements were the strongest at the 10-second (rho = 0.72, p<0.001) and 1-minute time intervals (rho = 0.74, p<0.001). At the 10-minute and 30-minute time intervals, the correlation values dropped to 0.58 and 0.44, respectively (both p<0.001). The ordinal logistic regression – assessing how well the automated observation can predict a manual observation – revealed that the odds ratios as well as the 95% confidence intervals for each time interval were higher than 1 (Tab. 1). Both odds-ratio estimates and 95% confidence intervals became smaller and closer to 1 with increasing time intervals (i.e., from 10 s to 30 min).

**Tab. 1.** Spearman-Rank correlations, p-values, odds ratio estimates, and 95% confidence intervals between the automatic and manual data for each time interval.

| **Time interval** | **Spearman’s Rho** | **p-value** | **Estimate** | **95% confidence interval** |
|---|---|---|---|---|
| 10 seconds | 0.72 | <0.001 | 1.70 | 1.54-1.89 |
| 1 minute | 0.74 | <0.001 | 1.54 | 1.44-1.67 |
| 10 minutes | 0.58 | <0.001 | 1.33 | 1.28-1.40 |
| 30 minutes | 0.44 | <0.001 | 1.18 | 1.14-1.22 |

The number of observations was 216, and the odds ratio auto score was 0.05 for each time interval.

When comparing manual and automated observations in Kaplan-Meier survival curves across all time intervals, the curves did not differ significantly (Fig. 2 A-D). The automated observations were more detailed and revealed more nuances in activity and survival than the manual observations. In survival curves from both manual and automated observations, survival probability dropped steeply at the end of the experiment, correlating with mortality in the individuals tested. Because the automated system took observations every 10 seconds during the day and night, it provided a much more detailed dataset than manual observations (Fig. 3).

**Figure 2.**
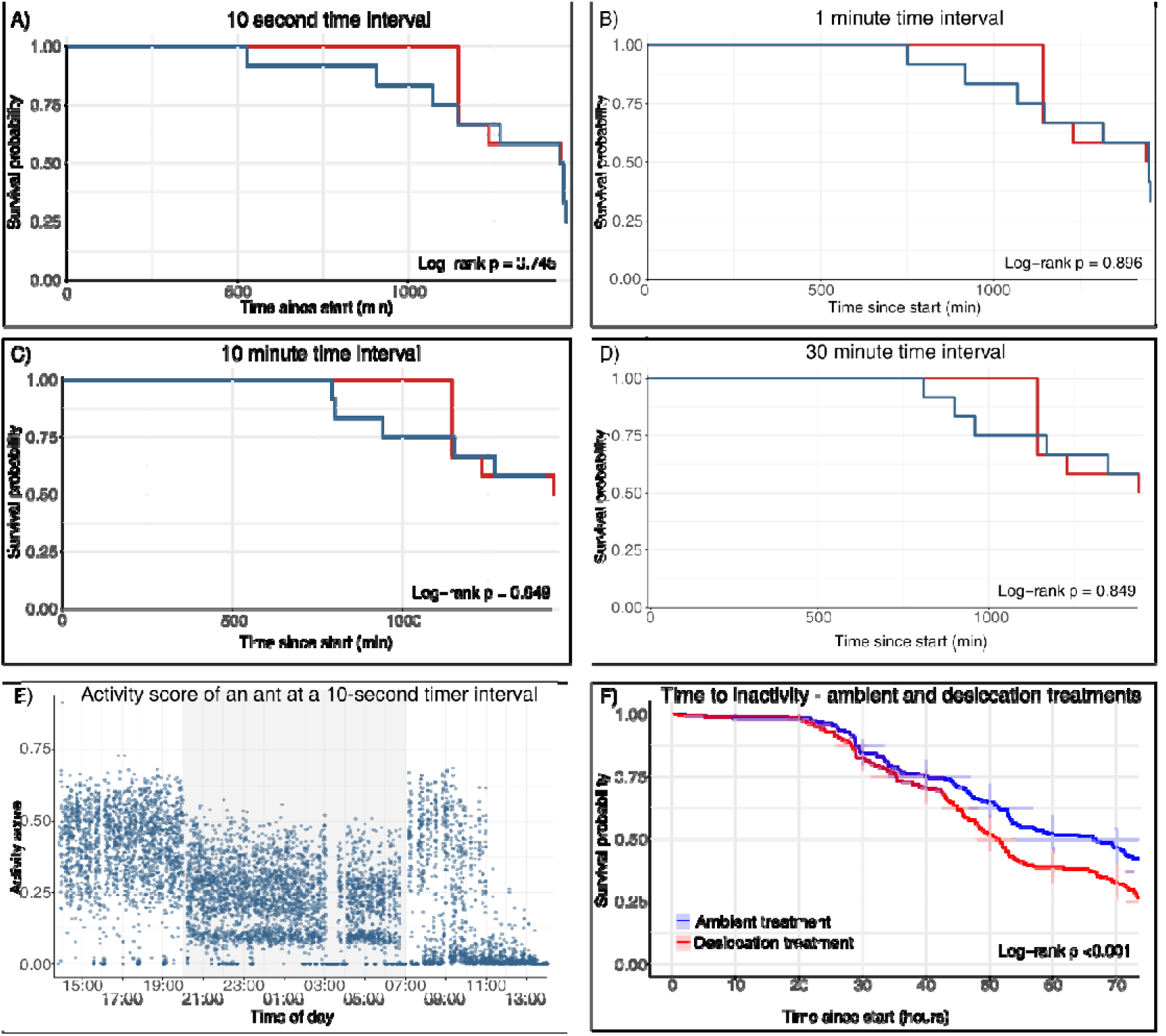
The Kaplan Meier survival curves and activity data comparing automated and manual observations. Kaplan-Meier survival curves from the automated data observations (blue colour) corresponded well to the survival curve of the manual observations (red colour) in Formica ants for the four time intervals A) 10 seconds, B) 30 seconds, C) 10 minutes, and D) 30 minutes. E) Exemplified activity for one ant displayed for 24 hours in 10-seconds intervals. F) Kaplan-Meier survival curves for ambient (blue) and desiccated (red) treatments. Ants overall performed significantly better in the ambient treatment than in the desiccation treatment.

### The automated setup is scalable and adaptable

We simultaneously tested 384 ants and gathered full data for each individual ant. Compared to our validation experiment with only 12 ants tested, this represents a 32-fold increase from 12 to 384 ants tested. We also tested two biologically different treatments to assess adaptability. Ants performed significantly worse under the desiccation treatment than under the ambient treatment (log-rank test: χ² = 15.2, df = 1, p < 0.001, Fig. 2 E). With 192 ants per treatment, ants performed similarly well at the start until around 18 hours (1,100 minutes), after which survival decreased in both treatments but at different rates. We first observed a significant difference between treatments at 2981 minutes (Fisher’s exact test, BH adjusted p = 0.048), with ambient ants outperforming desiccated ants. Fifty per cent of ants reached the inactivity criterion used to define death (LT50) under the desiccation treatment after approximately 51 h (3073 min), whereas approximately 60% of ants in the ambient treatment remained active at this time point. The ambient treatment reached LT50 after approximately 67 h (4020 min). The monitoring system operated throughout the experiment and showed no abnormalities in activity patterns.

## Discussion

In this study, we present an open-source automated monitoring system that allows to simultaneously record activity of almost 400 ants over multiple days and nights using infrared lights – for the first time, to our best knowledge. Our monitoring system, based on a two-camera Raspberry-Pi © system, generates objective results of individual ants allowing us to address evolutionary questions on activity and survival. We validated our results by comparing manual observations with observations gathered using the automated system, which revealed a close correspondence. Notably, the automated monitoring system revealed a high-resolution of ant activity, difficult to match with manual observations.

### Automated and manual observations showed a positive correlation, validating the monitoring system

The automated and manual observations correlated positively in three validation tests. We used three analyses— Spearman rank correlation, ordinal logistic regression, and survival analysis including log-rank tests—to assess whether the automated and manual observations yielded similar results. Across all time intervals, manual and automated observations were positively and significantly correlated. The strongest correlation was found at the shorter time intervals of 10 seconds and 1 minute (r = 0.74). With longer time intervals, the correlation values were lower but still significant, indicating that manual observations matched shorter time intervals better. This makes sense, as manual observers can better track organisms over short periods but may not be able to quantify whether an organism has moved over longer periods. At the same time, this highlights the advent of our system, allowing us to quantify activity and movement over longer periods. Such increased capture period theoretically allows our system to detect movement of slower organisms such as snails or caterpillars.

Like the correlation, the ordinal logistic regression model revealed similar results, thus supporting this conclusion. Across all time intervals, the automated system predicted manual observations with high precision, as shown by odds ratios consistently above 1 (with 95% confidence intervals that did not include 1). This indicates that higher automated activity scores are consistently associated with higher manual scores. Similar to the correlation, the odds ratio from the logistic regression between manual and automated observations decreased as the time intervals increased. This suggests that the correlation between the two observation methods is greatest at shorter time intervals.

The Kaplan-Meier survival curves revealed that the overall survival analysis results were highly correlated between automated and manual observations. This suggests that the system can record activity and survival data for species with a relatively continuous activity pattern. Notably, the automated system provided much higher resolution of survival probability than manual observations. This demonstrates that the automated system works well for continuous monitoring, including day and night shifts. The automated system does not underestimate survival for species with intermittent activity, as it continuously records activity every 10 minutes. One explanation for the decreasing correlation values with longer time intervals (i.e., measurement intervals from 10 s to 30 minutes) is that small horizontal movements over longer time can still result in a full-body movement at the end of the time interval, thus reducing the correspondence between the automated and manual observation.

### The automated system allows testing 384 ants across two humidity treatments demonstrating its scalability and adaptability

By simultaneously testing 384 ants across two humidity treatments, we demonstrated that the monitoring system is scalable and adaptable. It generated objective, detailed, and repeatable activity data in experiments that simultaneously tested up to 384 ants. It also captured variation across both treatments (ambient and desiccation) and revealed biologically relevant, significant differences between them. Specifically, we used two Raspberry Pi’s and four cameras, which allowed us to test 384 ants. If one additional Raspberry Pi is used with two cameras, 182 additional ants could be tested using the same setup. When using different containers (e.g., tubes), several hundred more individuals could theoretically be monitored. At the same time, the system can be adjusted to take observations at shorter or longer intervals, depending on the preferred model system and behavioural activity. These traits demonstrate the monitoring system’s scalability and adaptability. The system also ran continuously for at least 72 hours and generated continuous 10-minute interval measurements over approximately three days, which is realistically not feasible in such detail using manual observations or other systems that do not use near-infrared lights and cameras. During the experiment, the system successfully recorded and stored the planned number of images and analysed the data, further demonstrating its reliability.

The continuous day-and-night monitoring data showed no abnormalities and remained operative throughout the experiment. We observed that ants were almost constantly active during the day, but activity was reduced during the night, which corresponded to the known circadian rhythm of Formica ants (North, 1993). This result suggests that the near-infrared light does not disturb the circadian rhythm of these ants, as suggested overall for animal visual systems (Luo et al., 2011). The reduced activity patterns during the night could also be due to reduced contrast in the pictures between the ant and the background when using near-infrared light. For instance, Mielewczik et al. (2012) found that insects with a white or reddish colour tend to reflect near-infrared light. This would make the Formica ants, which have a red thorax and legs, less contrasted against the white background and could also explain a lower activity score when monitoring using near-infrared light.

The system can distinguish additional activity patterns besides survival. The amount of pixel change between observations indicates not only that an ant is still alive, but also how active it is. For example, large pixel-change values suggest greater movement between each picture, while lower pixel-change values suggest reduced movement and thus reduced activity. In turn, low values indicate the system can detect minor movement of legs or antennae, demonstrating the system’s sensitivity. For example, during the night, we observed two activity clusters, namely slightly moving or staying in the same place while moving body parts like legs and antennae. Such activity measurements were not the aim of our study. We focused on binomial outcomes where a pixel change demonstrated activity and no change no activity. Yet the results demonstrate that activity could theoretically be studied without changing the code. It demonstrates the system’s capability and adaptability (e.g., testing two humidity treatments). It should be noted that the number of pixels can vary depending on the camera used, so we recommend piloting before starting the experiments to determine the right balance of pixel change.

### Advancements of this monitoring system to other systems

Multiple monitoring systems exist that track organisms’ activity and survival (Stroustrup et al., 2013; Puchalt et al., 2021; Ohlsson et al., 2023; Salerno et al., 2026). However, many are specific to certain organisms, such as nematodes (Stroustrup et al., 2013) or solitary bees (Salerno et al., 2026). Such systems also do not allow tracking of fast animals (Stroustrup et al., 2013) or rely on visible light, which prevents tracking natural behaviour at night (Puchalt et al., 2021; Ohlsson et al., 2023). In contrast, our monitoring system is not restricted to wood ants and could be used for several other taxa across multiple developmental stages, with various behaviours or activity patterns. For example, other ant species could be tested immediately using the same desiccation assays. Examples of additional terrestrial taxa and developmental stages include larval and adult stages of aphids, beetles, earwigs, mites, moths, and termites, and caterpillars. Regarding behaviours, our system can, for example, be used to assess measures of activity, reaction time, and recovery during and after stress, latency between a trigger and a response, or foraging behaviour. Theoretically, the activity and survival of winged insects could also be quantified. By testing ants in two humidity groups using the same setup, we demonstrated a biologically meaningful difference that the system captured. The advantage of our system is that it can quantify biological differences by changing the experimental conditions, for example, by placing setups in multiple climate rooms to assess different temperature and humidity conditions. In turn, this allows testing various scenarios expected under climate change. By increasing or decreasing the observation period, the activity of both slow and fast animals can be quantified. Using visible and near-infrared light in our system allows to record and quantify activity during day and night over multiple days. In addition, our system is open-source and can be modified to meet the needs of any study. The hardware components of the system are relatively low-cost, with total costs of approximately €235,00 (materials purchased in spring 2026). As such, it is an accessible and attractive system for laboratories with a limited budget planning to conduct large-scale movement tracking in invertebrates. Lastly, the automated system allows generalising organisms’ activity over the full time interval. In contrast, manual observations only capture organisms’ activity at a single moment in time and are more prone to errors or artefacts.

### Limitations and mitigation strategies of the current setup

The current setup advances our possibilities to simultaneously assess multiple organisms over multiple days. Yet, some limitations of the setup and code exist. In our setup, activating a fan or engine can, for example, create vibrations that cause minor movements of organisms and thus introduce artefacts. Therefore, the results need to be checked carefully prior to analysis. This can be further mitigated by stabilising the setup, for example, by adding foam to absorb vibration. The camera captures movement from above, creating a 2D view of the test subjects. Compared to horizontal movement, vertical movement can only be detected to a lesser extent, which makes the current setup less suitable for flying insects such as fruit flies (Drosophila; Mouchiroud et al., 2016; Maya et al., 2023). One possibility is to add cameras to the side of the setup, which would reduce the number of individuals to be tested, as only the first row of tubes can be observed. This way, subjects can be tracked in three-dimensional space, allowing for a greater variety of containers. Such improvements need to be tested and validated in future research. Additional hardware improvements may offer another avenue for advancement. For example, by adding higher-resolution cameras, more detail can be observed in individuals, or more individuals could be tracked at the same time using one setup. Furthermore, the current software code cannot yet track or record specific behaviours of individuals. However, this can be addressed rather easily by changing the code of the program or by using existing software such as AntTracker (Sabattini et al., 2023), BORIS (Friard and Gamba, 2016), DeepLabCut (Mathis et al., 2018), Noldus EthoVision (https://noldus.com/ethovision), or ToxTrac (Rodriguez et al., 2018). With the current setup, the organisms must always remain visible, and the system has not been tested on multiple different species or on complex backgrounds. This restricts the use of opaque obstructions such as soil or vegetation and organisms with a reddish or white colour, which can reflect near-infrared light (Mielewczik et al., 2012). To address this, different background colours could be used. Notably, most of these limitations also apply to a manual observation of organisms.

In conclusion, our low-cost, open-source, and scalable camera system can quantify activity and survival for hundreds of organisms under different environmental conditions over multiple days and nights, reducing manual workload and observer bias. The successful validation of the automated activity (high correspondence of manual and automated observations) and implementation in a large-scale experiment (testing 384 ants in two treatments) demonstrate its scalability, adaptability, and reliability. More generally, our system can improve the reproducibility and efficiency of large-scale comparative studies on survival and activity in arthropods.

## Acknowledgements

We thank Peter Roessingh and Solin Wanders for helpful discussion when setting up the experiment as well as Maarten Tuijl and Daan Giesen for cutting the PMMA racks and creating the airtight boxes.

## Data and resource availability

All code and scripts can will be made publicly available as soon as the manuscript is published.

